# Tree species and tissue-specific variation in methane dynamics and methane-cycling genetic potential across European forest trees

**DOI:** 10.64898/2026.12.09.772250

**Authors:** Krishnapriya Thiyagarasaiyar, Dhiraj Paul, Johanna Kerttula, Milja Keski-Karhu, Kaido Soosaar, Ülo Mander, Katerina Machacova, Jukka Pumpanen, Henri M.P. Siljanen

## Abstract

Methane (CH_4_) is a potent greenhouse gas, and microorganisms play a central role in its production and oxidation. While CH_4_-cycling microorganisms have previously been identified in tree tissues primarily using 16S rRNA gene approach, their functional potential remains poorly understood. Here, we combined gas exchange measurements with probe-captured metagenomics to investigate CH_4_-cycling in four dominant European tree taxa: European beech (*Fagus sylvatica*), European hornbeam (*Carpinus betulus*), birch (*Betula pendula* and *Betula pubescens*), and Norway spruce (*Picea abies*) across a broad climatic transect. Functional genes associated with CH_4_ production (*mcrA*) and oxidation (*mmoX* and *pmoA*) were analysed in shoots (leaves and terminal branches) and wood cores. Shoot incubations indicated potential CH_4_ emissions from birch and spruce, whereas beech and hornbeam exhibited both CH_4_ uptake and emission. Internal stem wood CH_4_ concentrations were highest in beech (750 ppm) and lowest in hornbeam (-0.187 ppm) relative to ambient air. Functional gene analyses revealed tissue- and species-specific patterns in CH_4_-cycling potential. Differences in *mmoX*- and *pmoA*-associated community diversity across tree species and tissues suggest spatial variation in methanotrophic community composition within trees. These findings provide a functional, gene-based perspective on tree-associated CH_4_-cycling microorganisms and their potential contribution to forest CH_4_-cycling.

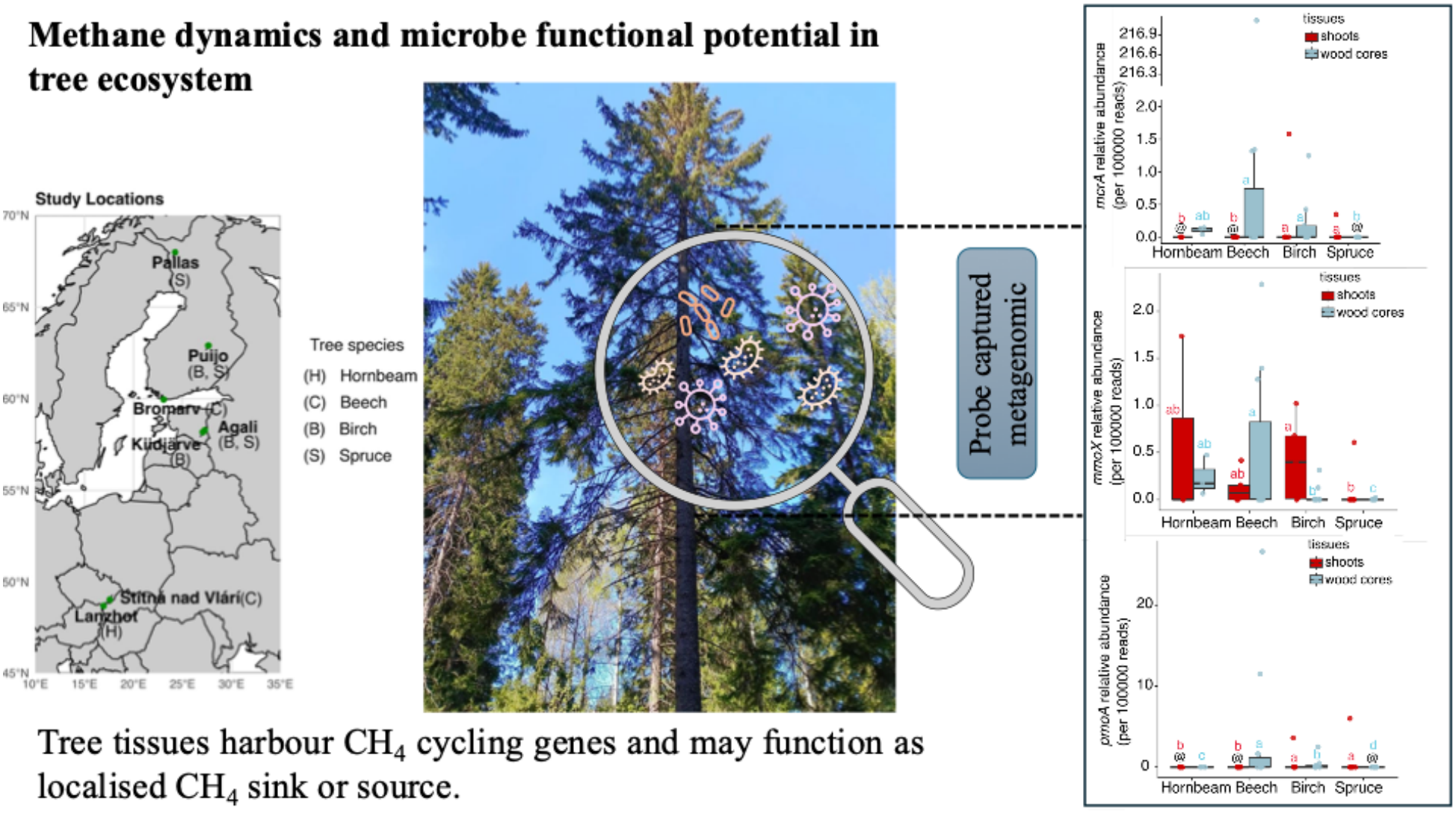

## Introduction

Methane (CH_4_) is a potent, short-lived, and atmospherically reactive greenhouse gas with a 100-year global warming potential of about 27–30 times relative to carbon dioxide (CO_2_).^1^ Atmospheric CH_4_ originates from both natural and anthropogenic sources. Among these sources, microbial production of CH_4_ through methanogenesis in soils is considered a major source of atmospheric CH_4_.^2^ On the other hand, upland soils can be important sinks of atmospheric CH_4_ due to the methanotrophic activity of soil microbes.^3^ However, substantial uncertainty persists in global CH_4_ budget estimates due to limited understanding of potential sources and sinks. Among these, trees have been identified as both sources and sinks of CH_4_, ^4–10^ further complicating this picture. Nevertheless, the microbial pathways and organisms responsible for CH_4_ production and consumption across different tree species and tissues remain poorly understood, despite their critical role in shaping tree-mediated CH_4_ fluxes.^11,12^ This highlights a key gap in understanding plant-associated CH_4_-cycling across different tree compartments.

Tree contributions to CH_4_ exchange are governed by underlying microbial and physicochemical mechanisms with leaves representing an important interface influencing ecosystem CH_4_ dynamics through multiple processes, including transpiration, photochemical CH_4_ production, and microbial metabolism within leaf tissues.^13–15^ Trees can also function as both CH_4_ sources and sinks through their stems and leaves. One proposed, yet still poorly constrained, pathway for CH_4_ production in trees involves methanogens (i.e., CH_4_-producing archaea), while CH_4_ consumption is mediated by methanotrophs (i.e. CH_4_-oxidizing bacteria). In addition, trees can act as conduits, transporting CH_4_ produced in soils through plant aerenchyma and releasing it via stems or leaves into the atmosphere.^16^ CH_4_ emissions from tree tissues have been reported under both anaerobic and aerobic conditions. Anaerobic emissions are commonly associated with microbial processes,^17^ whereas aerobic emissions may result from abiotic mechanisms such as UV-induced CH_4_ formation from plant compounds such as pectin, lignin, cellulose, methionine, and ascorbic acid^13,18^ or biotic processes involving saprotrophic fungi.^19^

CH_4_ exchange in tree systems has been widely studied, but previous research has primarily focused on tree stems as CH_4_ sources or sinks.^11,20,21^ Most studies report tree stems as net CH_4_ sources,^17,22,23^ and elevated CH_4_ concentrations have been detected inside both deciduous and coniferous trees.^24^ In contrast, hornbeam stems have been reported to contribute to atmospheric CH_4_ uptake,^25^ and tree woody surfaces have also been identified as potential CH_4_ sinks.^8^ A smaller number of studies have highlighted the role of tree leaves in CH_4_ exchange.^4,14,26,27^ More recently, microbial community structure in leaves, wood and bark has been explored using 16S rRNA gene sequencing, with studies covering multiple tissues^28^ as well as wood-specific communities.^29^ Although these studies provide valuable insights into taxonomic composition, they do not directly capture functional potential of CH_4_-cycling microorganisms.

This study aims to provide a more comprehensive understanding of microbial functional potential associated with CH_4_ dynamics in tree tissues, focusing on shoots and wood cores across four tree species: European hornbeam, European beech, silver and downy birch, and Norway spruce, along a latitudinal transect spanning temperate, hemiboreal, and boreal forests. Specifically, we aimed to (i) determine the presence and relative abundance of key CH_4_ producing and consuming genes, including *mcrA* (methyl-coenzyme M reductase subunit alpha), involved in methanogenesis, and *pmoA* (particulate methane monooxygenase subunit A) and *mmoX* (soluble methane monooxygenase subunit X), which are central to methanotrophy; (ii) evaluate tree species-specific and tissue-specific variation in CH_4_ dynamics and CH_4_-cycling gene abundance; and (iii) characterise the methanotrophic community structure across different tree tissues and tree species. This study provides new insight into the link between microbial CH_4_ functional potential and CH_4_ dynamics across distinct tree tissues and tree species using probe-captured metagenomics of the functional marker genes. We hypothesise that shoot and wood-core tissues create distinct microhabitats that are associated with microbial CH_4_-cycling potential, with additional variation among tree species reflecting both biological, chemical and geographical factors.

## Methods

### Sample collection for CH_4_ metabolism analysis

Sample collection was performed as previously described.^30^ This study builds upon our previous work^30^ by focusing on CH_4_ dynamics in the same experimental system and setup. In brief, ten forest sites spanning temperate, hemiboreal, and boreal climate zones were included to capture a wide geographic and climatic range. Tree shoot material (leaves or needles with terminal branches) and wood cores were obtained from dominant tree species, including European hornbeam (*Carpinus betulus* L.), European beech (*Fagus sylvatica* L.), downy birch (*Betula pubescens* Ehrh.), and silver birch (*Betula pendula* Roth.), and Norway spruce (*Picea abies* (L.) H. Karst.). Due to their comparable ecological traits, samples from downy and silver birch were pooled and analysed as a single functional group (“birch”). Sampling took place between May and September 2022 across forest stands located in Central and Northern Europe, including sites in the Czech Republic, Estonia, and Finland. These sites encompassed temperate (Lanžhot, Štítná nad Vláří), hemiboreal (Agali II, Kiidjärve, Bromarv), and boreal (Puijo, Kenttärova-Pallas) forest regions. To assess nutrient influence on CH_4_ dynamics and CH_4_-cycling gene abundances, nutrient datasets generated in previous study^30^ specifically shoot and wood ammonia (NH_4_^+^), shoot and wood nitrite (NO_2_^−^), shoot and wood nitrate (NO_3_^−^) were used.

### CH_4_ exchange measurements for shoots

CH_4_ exchange measurements from shoots were conducted following the protocol described by,^30^ with minor modifications for CH_4_ analysis. Shoot material (10–20 g fresh weight) was incubated in 500 mL airtight glass bottles containing 50 mL of 0.9% NaCl solution, with cut branch ends in contact with the solution. Bottles were incubated aerobically with atmospheric air (200 mL, ∼2 ppm of CH_4_); the time at which atmospheric air was added was defined as t_0_. The bottles were incubated for a total of 72 h under alternating light and dark conditions, consisting of repeated 24 h cycles with 12 h of light (photosynthetically active radiation, PAR 300 µmol m^-2^ s^-1^, 15 °C) followed by 12 h of darkness at 4 °C. Headspace gas samples were collected at t_1_ = 1 h, t_2_ = 24 h, and t_3_ = 72 h after bottle closure. Bottles without plant material were included as controls and incubated under identical conditions. Headspace gas samples were analysed for CH_4_ using an Agilent 7890B gas chromatograph (GC) (Agilent Technologies, Palo Alto, CA, USA) equipped with Gilson liquid handler GX271 autosampler (Gilson Inc., Middleton, WI, USA) and a Hayesep Q 80/100 mesh column and a flame ionisation detector (FID). Net CH_4_ exchange rates were calculated using the ideal gas equation, with negative values indicating CH_4_ uptake and positive values indicating CH_4_ production by shoots. The method detection limit (MDL) was calculated according to USEPA guidelines. Seven blank replicates produced a standard deviation of 1.09 × 10^−3^ ng CH_4_ g^−1^ h^−1^, resulting in an MDL of 3.42 × 10^−3^ ng CH_4_ g^−1^ h^−1^.

Although controlled incubations of shoots cannot replicate real-time CH_4_ fluxes, they provide a standardised and comparable approach for assessing the potential for CH_4_ production and consumption across species and sites. Sterilised controls were not included because sterilisation alters tissue structure, moisture content, and gas diffusion, which is unsuitable for comparison with natural tissues. Therefore, the incubation results were interpreted as indicators of CH_4_ exchange potential rather than precise estimates of biological CH_4_ production or consumption.

### CH_4_ concentration measurements in stem wood bore holes

CH_4_ concentration in stem wood bore holes was measured using the previously described method.^27,30^ Briefly, bore holes were sealed immediately after coring, and gas samples were collected after 5 minutes and analysed for CH_4_ using gas chromatography with FID. Concentrations were compared with ambient air to assess the CH_4_ consumption or production potential of the stem wood. Because ambient CH_4_ concentrations vary across sites and time, CH_4_ concentrations in stem wood were compared with ambient air concentrations measured parallel to the stem wood concentrations to determine the difference in CH_4_ concentrations in stem wood. Lower CH_4_ concentration inside the wood than outside indicates potential consumption, while higher internal concentrations indicate potential production.

### DNA extraction

DNA was extracted using the DNeasy PowerSoil Kit (QIAGEN, Hilden, Germany) following the manufacturer’s protocol. Briefly, 0.1–0.2 g of ground shoot and wood core material was used for each extraction. DNA quality and concentration were assessed using a NanoDrop spectrophotometer (NanoDrop Technologies, Wilmington, DE, USA) and a Qubit fluorometer (Thermo Fisher Scientific Inc., Waltham, MA, USA). For each tree species (n ≥ 3), extracted DNA samples were submitted for probe-captured metagenomic sequencing (Daicel Arbor Biosciences, Ann Arbor, Michigan, USA).

### Targeted metagenomics with probe capture and bioinformatic analyses

To assess the presence and diversity of tree-associated microorganisms capable of CH_4_ oxidation, we employed a probe-capture approach coupled with shotgun sequencing. Compared to conventional metagenomics^31^, this method offers higher sensitivity for detecting low-abundance microbial genes within host-associated ecosystems,^14,32–34^ as plant genomic DNA is largely excluded from sequencing.

Targeted metagenomic sequencing using probe capture was performed as described in.^30^ In this study, the captured metagenomic data were specifically analysed to quantify genes involved in CH_4_-cycling. Gene abundances were normalised to the total read counts of all captured genes. Thus, reported abundances represent the relative representation of target genes within the captured gene pool. Although both methanogenic and methanotrophic functional genes were quantified, methanotrophic communities were prioritized for community-level analyses because CH_4_-oxidation genes were comparatively abundant and showed significant associations with measured CH_4_ concentrations. A reference phylogeny of the *mmoX* and *pmoA* genes was constructed prior to the inclusion of environmental sequences. Curated reference sequences for *mmoX* and *pmoA* genes of cultured organisms were obtained from the NCBI nucleotide (nt)- and environmental (nt-env) database using HMMER searches. These sequences were aligned using MAFFT and analysed in IQ-TREE v2 to infer a maximum-likelihood tree with automated model selection and 1,000 bootstrap replicates.^35^ Environmental sequences from this study were then added to the reference dataset, realigned, and analysed using RAxML to generate a combined phylogenetic tree, allowing placement of study sequences within the established *mmoX* and *pmoA* phylogenetic framework. Following this, we used the Gappa tool, based on a robust *mmoX* and *pmoA* reference phylogeny, to determine the taxonomic affiliations and relative abundances of *mmoX and pmoA* communities. The metagenomic sequencing data in this paper have been deposited at the SRA-NCBI (https://www.ncbi.nlm.nih.gov/) under BioProject accession no.: PRJNA1307397 (https://www.ncbi.nlm.nih.gov/bioproject/1307397).

## Statistical analysis

All the data were checked for normality using Shapiro-wilk test. Pairwise comparisons between shoot samples and blank controls were performed using the Wilcoxon rank-sum test. To address potential confounding by location, all mixed models were fitted with tree species as the fixed effect and location as a random effect, and effect sizes, 95% confidence intervals, and false discovery rate (FDR)-adjusted *p*-values were obtained using the lme4, performance and emmeans packages. Generalised linear mixed models were applied to CH_4_-cycling gene abundances and Δ CH_4_ concentrations in stem wood because model residuals did not meet normality assumptions, while linear mixed models were used for the CH_4_ exchange rates in the shoot. The significant effects of tree species, tissue types, and their interaction were tested using a non-parametric aligned rank transform (ART) ANOVA^36^. Spearman correlations were computed and visualised with corrplot. Stepwise linear models were used to examine relationships between CH_4_ exchange or concentration, nutrient variables, and CH_4_-cycling gene abundances. Model selection was based on Akaike Information Criterion (AIC), and only variables retained in the final models are reported. All analyses were performed in R (v4.4.0).

## Result

### CH_4_ exchange and CH_4_ concentration across tree species

CH_4_ exchange rate in shoot samples observed during the incubation assay varies significantly (*p* < 0.05) across tree species (Fig. 1A). Location-specific data are provided in Figure S1A. Both birch (0.04–0.09 ng CH_4_ g⁻¹ h⁻¹) and spruce (0.01–0.05 ng CH_4_ g⁻¹ h⁻¹) exhibited a positive CH_4_ exchange rate, suggesting net CH_4_ emission. Both species exhibited CH_4_ exchange rates that were significantly different from the blank controls (*p* < 0.05).

**Fig. 1:**
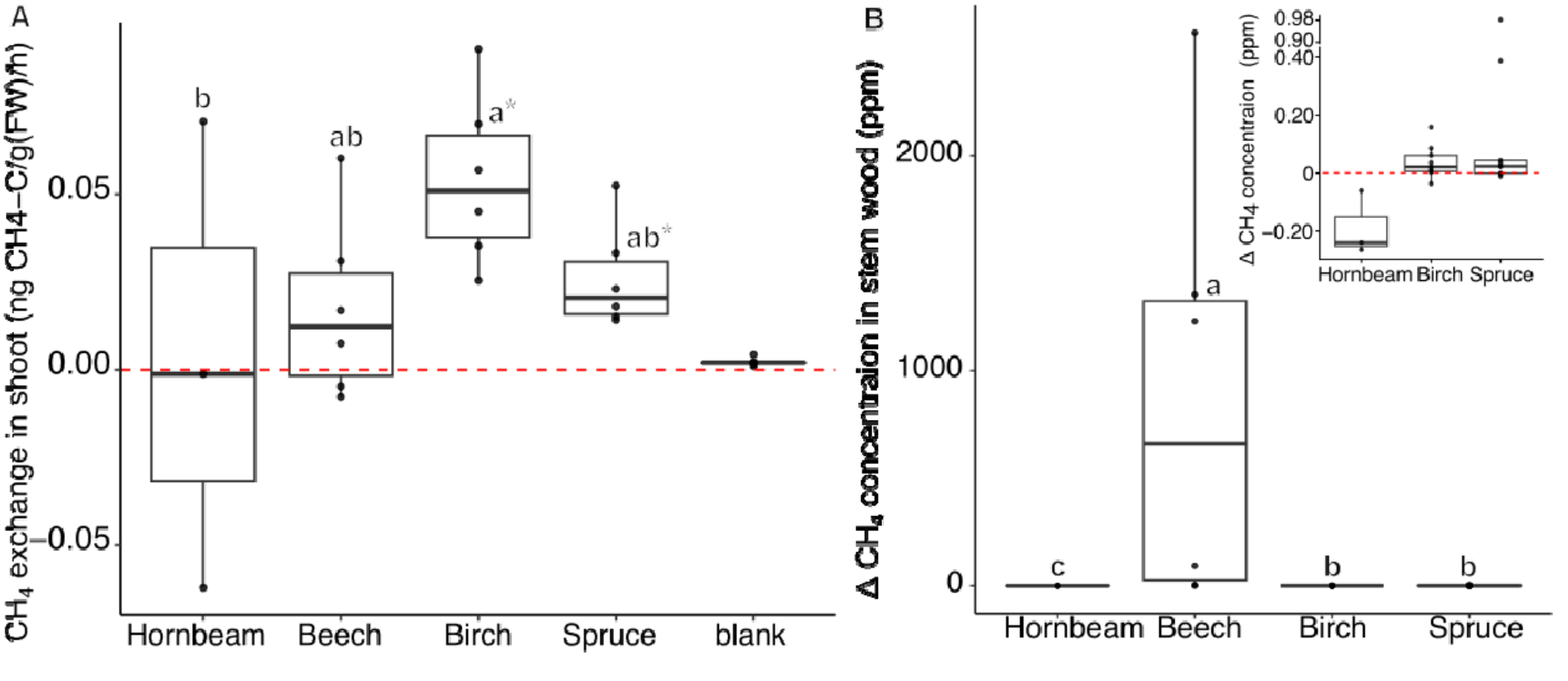
CH_4_ dynamics of tree tissues: (A) CH_4_ exchanges in shoots. (B) CH_4_ concentration (i.e. CH_4_ concentration in the stem wood – ambient CH_4_ concentration) in stem wood. The subplot in panel B shows a more detailed view of the concentration differences for hornbeam, birch and spruce. The box plots summarise the data (median and interquartile range), with individual data points shown as black dots, and the black line within the box represents the median. Significant differences are indicated by different letters and were determined separately across trees for CH_4_ exchanges across trees in A, and CH_4_ concentration in B (FDR-adjusted *p* < 0.05; pairwise comparison of estimated marginal means). An asterisk indicates a statistically significant difference (*p* < 0.05; Wilcoxon) between trees and blank in A.

Stem wood CH_4_ concentrations varied among tree species, spanning values both above and below atmospheric CH_4_ concentrations. Corresponding location-specific data are provided in Figure S1B. The negative sign on the difference in CH_4_ concentrations of stem wood (Δ CH_4_; e.g. –0.187 ppm in hornbeam) is a result of a concentration difference between gas concentration in the hole and ambient gas concentration, i.e., expresses as a gas consumption potential of the wood (Fig. 1B). High CH_4_ concentration in beech stem with mean value of +749.73 ppm, suggesting CH_4_ emission.

### CH_4_-cycling gene relative abundance across tree tissues and tree species

Our study detected the presence of methanogen (*mcrA*) and methanotroph genes (*mmoX* and *pmoA*) across all tree species and tree compartments analysed (shoots and wood cores) (Fig. 2A, 2B, and 2C). Gene-specific patterns further varied significantly (FDR-adjusted *p* < 0.05; Table S1–S2) among species. Additional site-specific variation in CH_4_-cycling genes is shown in Supplementary Figures S2–S3. Among CH_4_-cycling genes in shoots, *mcrA* and *pmoA* gene abundances were statistically higher (FDR-adjusted *p* < 0.0001; Table S1) in birch (*mcrA*: 0.32 ± 0.71 per 100,000 reads, *pmoA*: 0.72 ± 1.61 per 100,000 reads) and spruce (*mcrA*: 0.06 ± 0.14 per 100,000 reads, *pmoA*: 1.00 ± 2.45 per 100,000 reads) than in other tree species. In contrast, *mmoX* gene abundance in shoots was statistically higher (FDR-adjusted *p* = 0.0005) in birch (0.42 ± 0.44 per 100,000 reads) than in spruce.

**Fig. 2:**
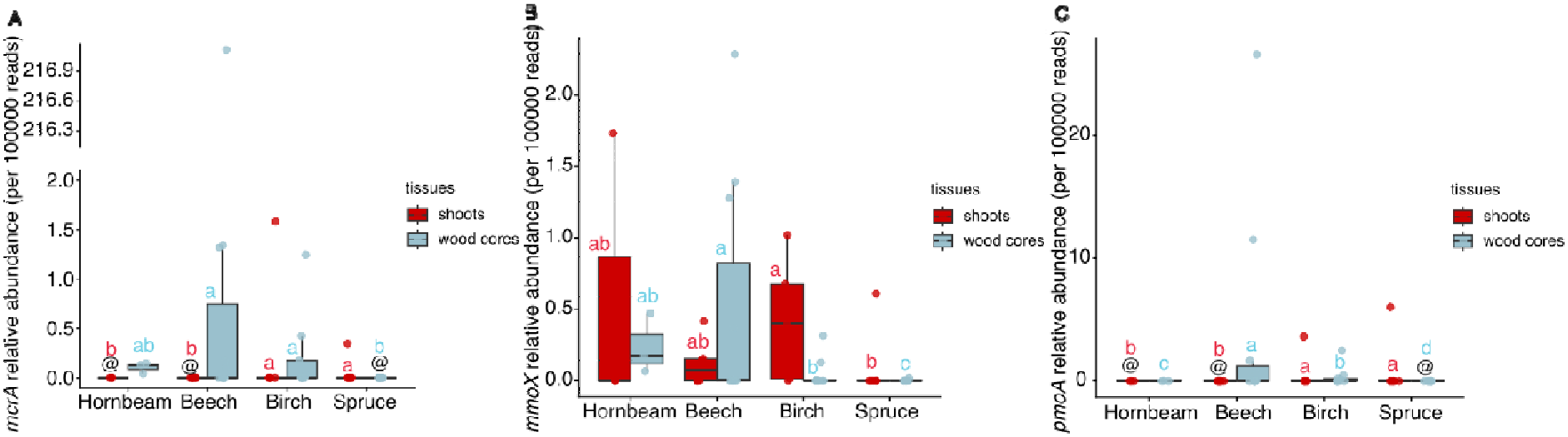
Relative abundances of CH_4_-cycling genes in shoots and wood cores of different tree species: (A) *mcrA*, (B) *mmoX*, (C) *pmoA*. Relative abundances were calculated as counts normalised to total sequencing reads. Box plots summarise the distribution of values, with individual data points shown as dots (blue for shoots and red for wood cores), and the dashed line within each box representing the median. Significant differences are indicated by different letters and were determined separately for each gene across different trees (FDR-adjusted *p* < 0.05; pairwise comparison of estimated marginal means). @ indicates that no reads were detected, and relative abundance is below the detection limit.

In wood cores, *mcrA* relative abundance was significantly higher in beech (20.00 ± 65.38 per 100,000 reads) and birch (0.21 ± 0.41 per 100,000 reads) than in spruce (FDR-adjusted *p* < 0.0001; Table S2). Similarly, *mmoX* relative abundance was higher in beech (0.49 ± 0.80 per 100,000 reads) compared to birch (FDR-adjusted *p* = 0.005) and spruce (FDR-adjusted *p* < 0.0001). Beech also showed statistically higher *pmoA* relative abundance (3.68 ± 8.32 per 100,000 reads) than other tree species (FDR-adjusted *p* < 0.004). These results demonstrate distinct species- and tissue-specific distributions of CH_4_-cycling genes across the studied tree species.

Generalised linear mixed-effects models showed that, in the case of shoot tissues, tree species explained a large proportion of the variance in most CH_4_-cycling genes, accounting for 84–91% of the variance in *mcrA* and *pmoA* (Table S3). In these models, the location effect was singular, indicating minimal influence of the location on gene abundance. An exception was *mmoX*, for which the proportion of explained variance increased from 43% to 94% when location was included in the model, suggesting location plays a major role. In wood cores, tree species explained between 73% and 91% of the variance across all CH_4_-cycling genes, while the location effect again remained singular, suggesting a limited role of site-specific factors.

### Linkages between the CH_4_-cycling gene and CH_4_ exchange

The non-parametric aligned rank transform ANOVA analysis showed that CH_4_-cycling genes, such as *mcrA* (*p* < 0.1) and *mmoX* (*p =* 0.05), had significantly different abundance across tree species (Table 1). Notably, the findings also reported that CH_4_-cycling genes, such as *mcrA* (*p* < 0.001) and *pmoA* (*p* < 0.01), vary significantly across tree tissues. Interestingly, a significant interaction between tree species and tree tissues was observed across all CH_4_-cycling genes.

**Table 1.**
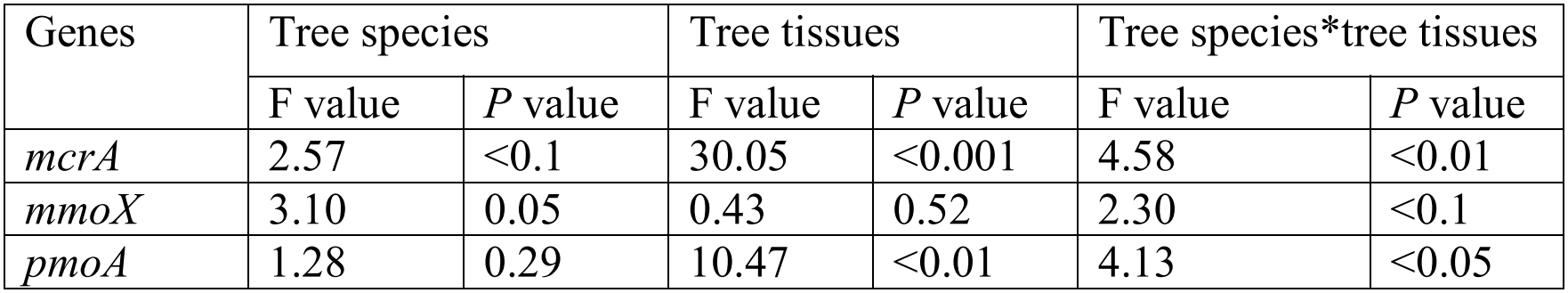
Results of the non-parametric aligned rank transform ANOVA testing the effects of tree species, tree tissues and their interactions on each parameter.

Correlation analysis revealed that in shoots, NO_2_^+^ content was significantly negatively associated with *mmoX* gene (R = –0.63, *p* < 0.01; Fig. 3A). The CH_4_ exchange rate was also significantly positively correlated with shoot NH_4_^+^ content (R =0.46, *p* < 0.05; Fig. 3A). In wood cores, wood NH_4_^+^ content was significantly negatively associated with *mmoX* (R = –0.50, *p* < 0.05) and methanogen: methanotroph gene (R = –0.47, *p* < 0.05; Fig. 3B). A comparable relationship was observed in linear models assessing the linkage between CH_4_ dynamics, nutrient content, and the relative abundance of CH_4_-cycling genes (Table 2).

**Fig. 3.**
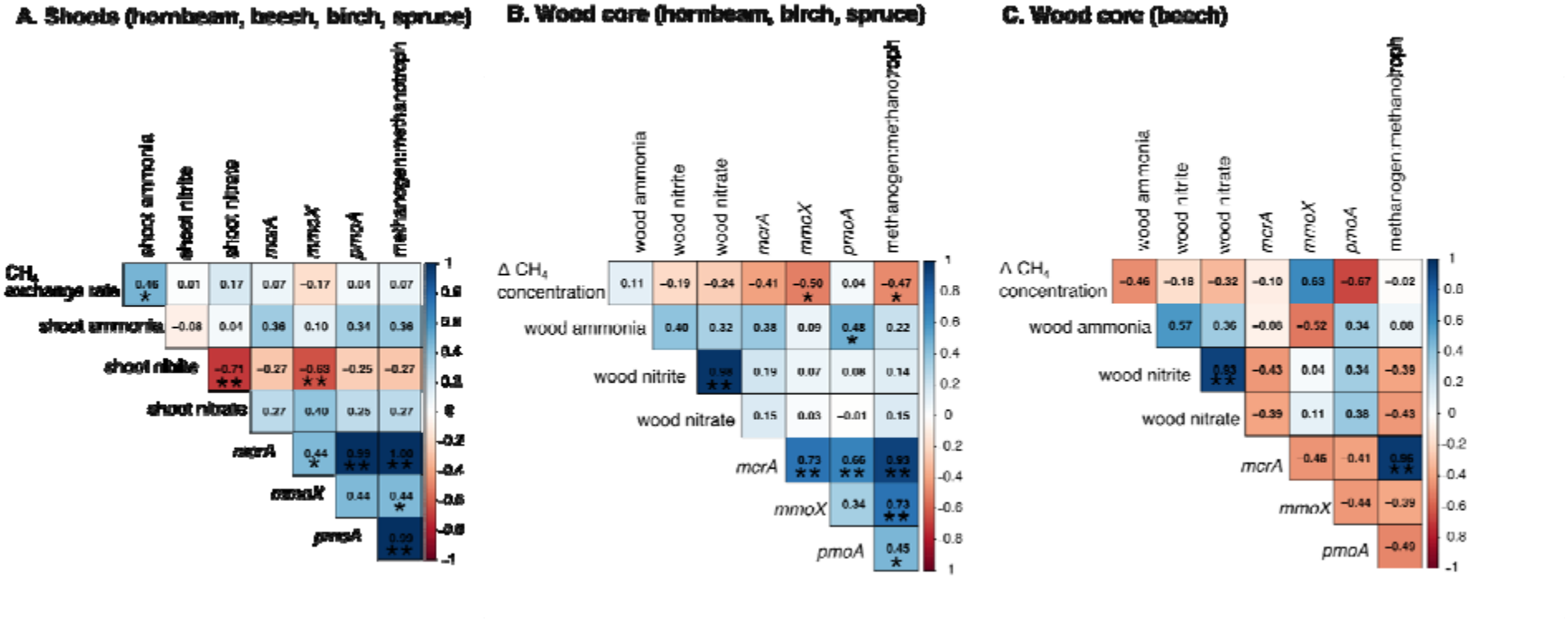
Correlation analysis of CH_4_ dynamics (exchange and concentration), nutrient variables and microbial gene abundances in shoots (A) and wood cores (B and C). Panel A presents results for all studied tree species analysed together. Panel B shows results for hornbeam, birch, and spruce, whereas Panel C shows results for beech only. The analyses were performed separately because beech exhibited very high CH_4_ concentrations. The colour indicates the Spearman correlation coefficient and reflects the strength and direction (positive or negative) of the correlation. Asterisks indicate a statistically significant correlation (\*\**p* < 0.01, \**p* < 0.05).

**Table 2.** Step-wise linear models to examine the relationship between CH_4_ exchange or concentration, nutrient variables and CH_4_-cycling gene abundance

| Model | Selected variables | *AIC Value | F value | *P* value |
|---|---|---|---|---|
| Shoot CH<sub>4</sub> exchange ~<br>shoot ammonia + shoot nitrite + shoot nitrate + *mcrA* + *mmoX* + *pmoA* + methanogen:methanotroph gene | Shoot ammonia | -139.64 | 9.02 | <0.01 |
| wood CH<sub>4</sub> concentration ~<br>wood ammonia + wood nitrite + wood nitrate + *mcrA* + *mmoX* + *pmoA*+ methanogen:methanotroph gene | *mmoX* | 687.81 | 57.93 | <0.001 |
|  | methanogen:methanotroph gene | 679.08 | 11.71 | <0.01 |

**\***Akaike Information Criterion (AIC) was used for model selection, and only significant variables are reported. Multicollinearity among predictor variables was assessed in wood cores using variance inflation factors (VIF), and all variables showed low collinearity (VIF < 3).

### Community structure revealed by probe-captured metagenomics of *mmoX* and *pmoA*

Microbial community structure of *mmoX* varied across tree species and tissue types. Spruce and hornbeam showed higher *mmoX* diversity in shoot tissues than in wood, whereas beech and birch exhibited higher *mmoX*-associated community diversity in wood cores than in shoots (Fig. 4A and 4B). Several *mmoX*-associated taxa displayed clear tissue specificity, with *Caballeronia zhejiangensis* and *Hartmannibacter diazotrophicus* detected exclusively in shoots, while *Marinibacterium* sp. and *Mesorhizobium* were restricted to wood core samples. In contrast, *Mycolicibacterium* (formerly Mycobacterium), *Pseudonocardia*, *Nocardioides*, *Bradyrhizobium*, *Amycolaptosis*, *Methylobacterium* were detected among the *mmoX*-associated taxa in both tissue types.

**Fig 4.**
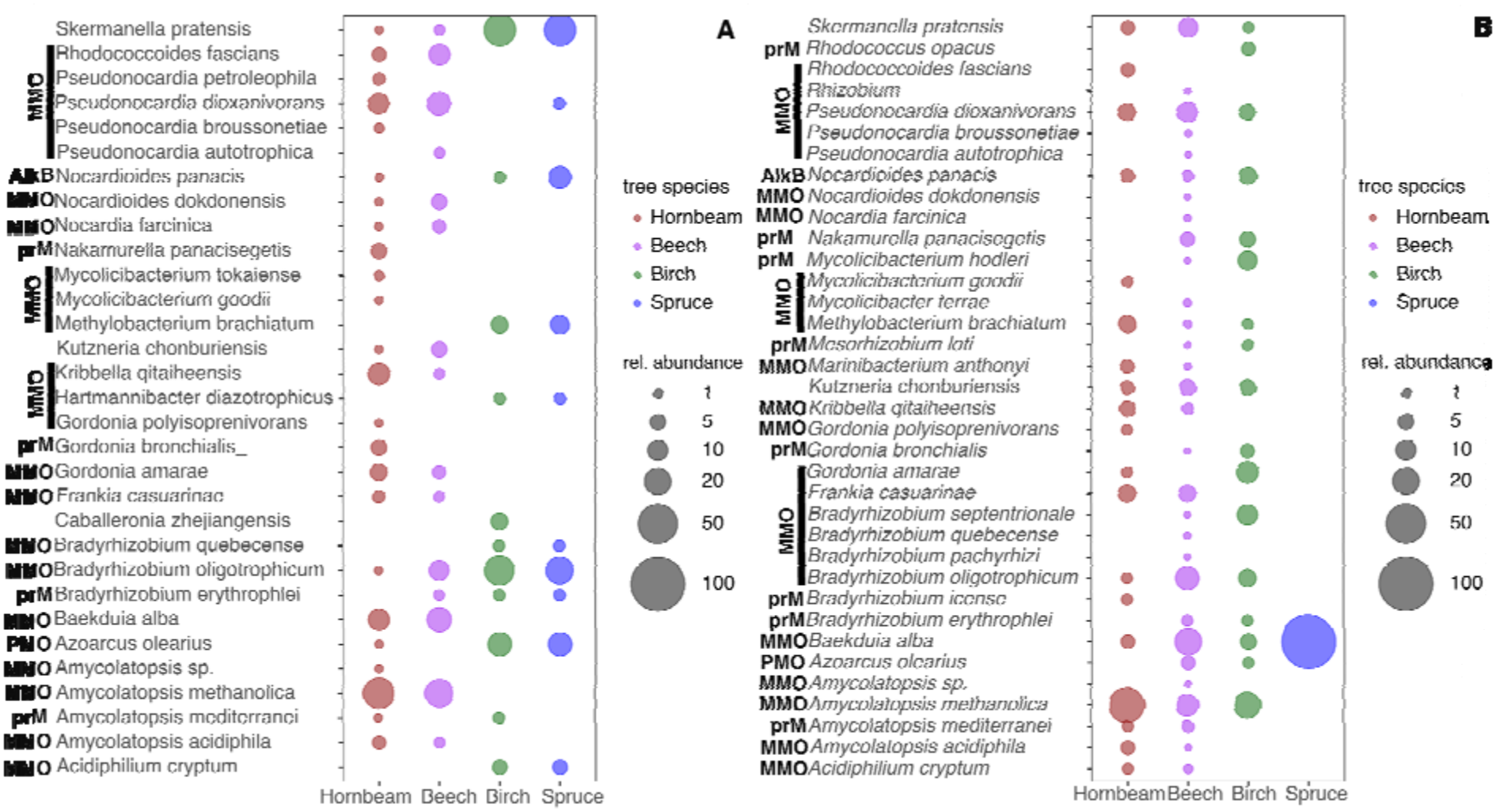
*mmoX*-associated community structure in shoots (A) and wood cores (B) based on species-level taxonomic classification. Taxa are grouped by monooxygenase gene family type, including methane monooxygenase (MMO), propane monooxygenase (prM), phenol monooxygenase (PMO), and alkane monooxygenase (AlkB), all belonging to the soluble diiron monooxygenase (SDIMO) family, as annotated in the NCBI database. Colors indicate tree species, and circle size represents relative abundance.

In shoot tissues, *pmoA*-associated CH_4_-oxidising taxa were also detected, with *Methylomicrobium* present in spruce shoots and *Methylocystis hirsuta* and *Methylocystis echinoides* present in birch shoots whereas wood cores additionally harboured a broader range of *pmoA*-associated methanotrophic taxa, including *Methylosoma*, *Methylosinus*, *Methylomicrobium*, *Methylocystis*, *Methylocapsa*, *Methylocaldum*, and *Methylobacter* (Fig. 5A and 5B). Probe-captured metagenomic analysis of *pmoA* identified microbial taxa associated with ammonia (NH_3_) oxidation (e.g., *Nitrosomonas*, *Nitrosospira*, *Nitrosococcus, Nitrosovibrio, Nitrosomonas*), in both shoots and wood cores, reflecting the well-established phylogenetic relatedness between particulate methane monooxygenase (pMMO) and ammonia monooxygenase (AMO) genes. Additional site-specific variation in *mmoX* and *pmoA* diversity is shown in Supplementary Table S4–S7.

**Fig. 5.**
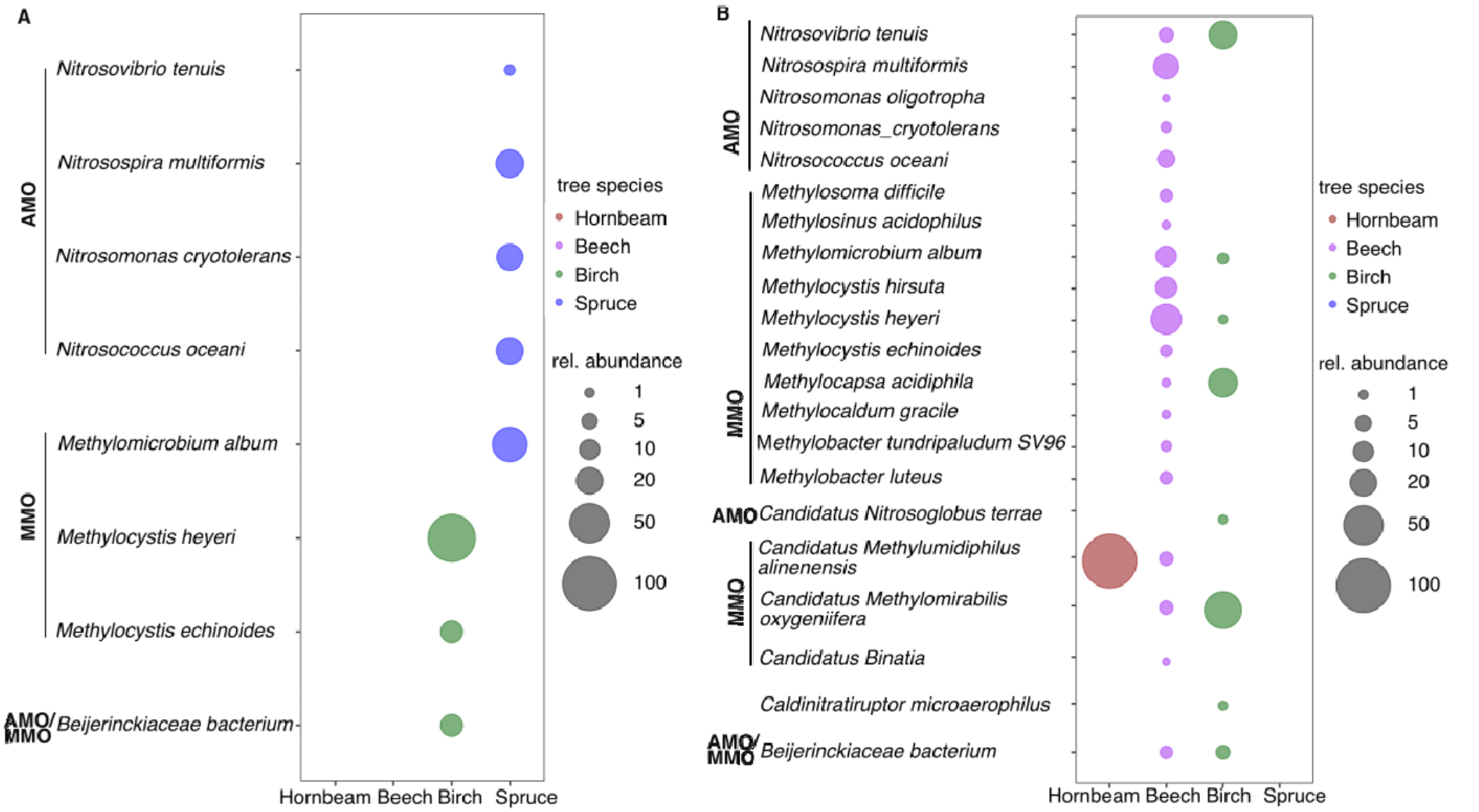
*pmoA-*associated community structure in shoots (A) and wood cores (B) based on taxonomic classification at the species level. Taxa are grouped according to the presence of AMO and pMMO, two closely related enzymes, as annotated in the NCBI database. Colors indicate tree species, and circle size represents relative abundance.

## Discussion

Our results support the hypothesis that shoot and wood core tissues contain distinct microorganisms that may associate with CH_4_-cycling potential, with additional variation among tree species that may reflect biological and chemical traits as well as environmental conditions.

### Relationships between CH_4_ exchange and CH_4_-cycling genes in shoots

Despite higher relative abundances of CH_4_-cycling genes in birch and spruce shoots, gene patterns alone did not consistently explain the direction of CH_4_ exchange. Birch trees nevertheless showed comparatively higher CH_4_ exchange rates, suggesting that CH_4_ emissions may be driven by high microbial activity rather than gene relative abundance alone, even when *mcrA* occurs at relatively low levels, consistent with the study showing that relationships between functional gene abundance and process rates are often weak.^37^ Shoots are expected to represent aerobic microenvironments relative to internal wood tissues, which likely favors CH_4_-oxidising genes such as *mmoX* and *pmoA* over the methanogenesis marker *mcrA*. Previous studies also reported higher abundances of methanotroph than of methanogen genes in the shoots.^38^ Despite this apparent dominance of CH_4_-oxidising genetic potential, net potential CH_4_ emission from shoots was still observed in beech, birch and spruce, indicating that CH_4_ production likely exceeded CH_4_ oxidation under the incubation conditions.

The decoupling between functional gene distributions and CH_4_ exchanges in shoots could also suggest that shoot-level CH_4_ emissions are not solely driven by microbial methanogenesis. Alternative mechanisms may contribute to CH_4_ release under aerobic conditions. Elevated NH_4_^+^ availability has been proposed to inhibit CH_4_ oxidation pathways and may therefore potentially enhance CH_4_ release under some conditions.^39^ In addition, abiotic CH_4_ formation under aerobic conditions, including photochemical processes driven by UV radiation, has been reported in plant tissues^13,18,27^ and may represent a CH_4_ source independent of microbial methanogenesis. CH_4_ production might also be influenced by mechanical injury during shoot sampling, i.e. separation from the intact plant.^40^ These processes could help explain why CH_4_ emissions occur from shoots even when methanotrophic gene abundance exceeds that of methanogenic markers. Together, these observations propose that CH_4_ exchange in shoots may be governed by a combination of microbial and non-microbial processes.

### Relationship between internal CH_4_ concentration and CH_4_-cycling genes in wood cores

In contrast to shoots, CH_4_-cycling gene patterns in wood tissues were more consistent with internal CH_4_ concentrations across tree species, suggesting a stronger association between genetic potential and CH_4_ production in stem wood. Beech wood exhibited a higher relative abundance of *mcrA* compared to *pmoA*, indicating a greater potential for methanogenesis than CH_4_ oxidation, consistent with the elevated CH_4_ concentrations observed in beech stems. This pattern aligns with previous findings showing that beech stems can emit CH_4_ (146.3 ± 12.1 mg CH_4_ m^−2^ stem area) even when surrounding soils act as a CH_4_ sink, suggesting that stem-associated CH_4_ production occurs independently of soil CH_4_ dynamics.^7^ The elevated *mcrA* signal detected in beech wood is consistent with the possibility that internal stem processes contribute to CH_4_ production in beech trees.

In birch wood, *pmoA* gene abundance was higher than that of *mmoX* and *mcrA*; nevertheless, the methanogen-to-methanotroph ratio of approximately 0.8 suggested that methanogenic and methanotrophic potentials were relatively balanced (Figure S4). This balance between CH_4_ production and oxidation potential is consistent with the net CH_4_ emission observed from birch wood. In contrast, hornbeam wood, which showed net CH_4_ consumption, exhibited comparatively lower relative methanogenic potential, consistent with greater CH_4_-oxidizing potential. Notably, methanotrophic taxa, including *Candidatus Methylumidiphilus*, were detected within hornbeam wood, suggesting a potential link between methanotrophic communities and CH_4_ consumption. This observation is also consistent with previous findings that identified hornbeam stems as a CH_4_ sink (−6.83 ± 0.53 µg CH_4_ m^−2^ stem area h^−1^).^25^ Interestingly, in spruce wood, potential CH_4_ emission was observed even though *mcrA* was below the detection limit, suggesting that the emission could be linked to CH_4_ transport from soil. Furthermore, despite high CH_4_ concentrations detected in beech stems, CH_4_-oxidising microbes were also present in these tissues. This suggests that beech stems may provide suitable habitats for low-affinity methanotrophs detected in our study such as *Methylobacter*, *Methylosoma*, *Methylosinus*, which are typically associated with environments characterised by high CH_4_ availability.^14,41^ Together, these patterns indicate that the relative balance between methanogenic and methanotrophic potential may be associated with whether wood tissues function as net sources or sinks of CH_4_.

### Variation in CH_4_ dynamics across tree species and tissues

Together, these tree species-specific and tissue-specific patterns suggest that interactions between host species and tissue type may influence CH_4_-cycling potential within trees. The observed differences in the relative abundances of *mcrA*, *pmoA*, and *mmoX* across tissues indicate that the genetic potential for CH_4_ production and CH_4_ oxidation is unevenly distributed within tree interiors. Previous studies have shown that both broadleaves and conifers can consume atmospheric CH_4_ through their leaves^4^ and stems.^6,8^ In contrast, Scots pine from boreal regions have been reported to exhibit CH_4_ emissions from both shoots and stems.^42^ These findings indicate that CH_4_ dynamics can vary between tree species and tissues. Supporting this view, Vainio et al. (2022)^43^ reported that differences in tree species physiology influence CH_4_ exchange, with birch exhibiting higher stem CH_4_ emissions, whereas spruce showed greater CH_4_ emissions from shoots. In addition, physiological processes such as photosynthesis may modulate CH_4_ fluxes by increasing carbon availability and stimulating microbial respiration and organic matter degradation within plant tissues.^44^ Overall, this spatial heterogeneity in CH_4_-cycling gene distribution and CH_4_ exchange likely contributes to variability in CH_4_ consumption and emission among tree species and tissues.

### Divergent *mmoX* and *pmoA* associated communities and their potential role in CH_4_-Cycling

The observed differences in the diversity of *mmoX*- and *pmoA*-associated microbial communities across tree species and tissue types indicate strong spatial structuring of microbial assemblages within trees. Variation in community diversity between wood cores and shoots suggests that internal woody tissues and shoots represent distinct ecological niches that may contribute to differences in methanotrophic community composition. Notably, most of the communities classified under the MMO group within the *mmoX* community structure have also been reported in previous studies,^14,38^ indicating that these taxa are consistently associated with CH_4_-cycling environments across ecosystems. The partitioning of *mmoX*- and *pmoA*-associated communities may be further influenced by variation in copper availability within plant tissues. Expression of sMMO (i.e., enzyme encoded by *mmoX*) is favoured under low copper conditions, whereas pMMO (i.e., enzyme encoded by *pmoA*) requires copper for activity.^45^ Copper deficiency has been reported to occur more readily in coniferous species than in broad-leaf trees,^46^ which may contribute to the observed differences in methanotrophic community composition in spruce.

Methanotrophs are known to require bioavailable N to sustain their metabolism.^47,48^ Consistent with this, we observed positive correlations between N content and CH_4_-cycling gene abundance in both shoots and wood cores. The presence of *pmoA* gene-harbouring communities may also indicate possible overlap between CH_4_ and NH_3_ oxidising microbial groups, given the close structural and evolutionary relationship between AMO and MMO. However, elevated NH_4_^+^ availability may also suppress CH_4_ oxidation due to competitive inhibition between NH_3_ and CH_4_ at the MMO active site, potentially reducing CH_4_ oxidation activity under high N conditions.^49^ Although we detected low abundance of canonical sMMO-encoding (*mmoX*) methanotrophs in our samples, our results indicated the presence of methane, propane, phenol and alkane monooxygenase–encoding communities likely affiliated with non-canonical members of the soluble diiron monooxygenase family. These monooxygenases are phylogenetically related to sMMO and may share functional similarities.^50–52^ Recent evidence suggests that some propane-oxidising microorganisms may also capable of CH_4_ oxidation, indicating potential functional overlap between propane- and CH_4_-oxidising microorganisms. ^53^ However, the contribution of these taxa to CH_4_ cycling within tree tissues remains unclear.

Interestingly, *Mycolicibacterium* encoding *mmoX* gene (formerly *Mycobacterium*^54^) was detected in both tissue types. Members of this lineage have recently been reported to exhibit aerobic CH_4_ oxidation^55^ and tolerance to high NH_3_ concentrations.^56^ Although a lower abundance of *pmoA* compared to *mmoX* was observed, the *pmoA* community included canonical methanotrophs such as *Methylocystis*,^57,58^ *Methylocapsa*,^57^ and *Methylosinus*,^59^ which are well-known CH_4_ oxidisers. Nevertheless, the low abundance of *pmoA*-carrying canonical methanotrophs suggests that CH_4_ oxidation may be partly associated with *mmoX*-related microbes in certain tree species, as supported by correlation analysis showing a strong negative association of *mmoX* gene abundance with stem CH_4_ concentration. However, this interpretation remains tentative due to the limited evidence for methanotrophic activity in cultured representatives of these organisms. Together, these findings suggest that tree species, tissue type, and nutrient availability jointly structure the distribution and functional potential of CH_4_-cycling microbial communities within trees.

## Conclusion

This study advances our understanding of CH_4_-cycling within tree tissues by examining relationships between microbial functional potential and CH_4_ dynamics across tree species and tissue types. Tree tissues harbour diverse CH_4_-cycling genes that vary across tissue types and tree species. Distinct tree species-specific patterns were observed in shoot CH_4_ exchange and stem wood CH_4_ concentration. Methanotrophic community analysis further revealed the presence of canonical CH_4_-oxidizing taxa across tissues, with variable distribution reflecting niche differentiation within tree compartments. However, the activity of CH_4_-cycling microorganisms within tree tissues remains limited in this study, as our analyses are based on gene presence rather than expression. Further studies combining *in situ* flux measurements with gene expression analyses are required to link microbial activity to observed CH_4_ exchange. Overall, these findings provide new insight into the spatial distribution of CH_4_-cycling functional potential within trees and highlight the importance of considering tree-associated microorganisms in studies of forest CH_4_ cycling.

## Supporting Information

The Supporting Information is provided.

Pairwise species comparisons of CH_4_-cycling gene abundance and CH_4_ exchanges in shoots (Table S1); Pairwise species comparisons of stem wood CH_4_ concentration and CH_4_-cycling gene abundance in wood cores (Table S2); Mixed models evaluating tree species effects on CH_4_-cycling genes and CH_4_ dynamics (Table S3); CH_4_ exchange in shoots and Δ CH_4_ concentration in stem wood across locations (Figure S1); CH_4_ cycling gene in shoots and wood cores across locations (Figure S2–S3); *mmoX*-and *pmoA*-associated microbial taxa in shoot and wood cores across sampling locations (Table S4–S7); Methanogen: methanotroph ratio in shoots and wood cores across tree species (Figure S4).

## Author contributions

HS conceived the ideas and designed the methodology. KT, DP, JK, KS, KM, and HS collected the samples. KT and MK conducted the experiments. KT and DP performed the bioinformatic analysis. KT analysed the data and wrote the original draft. KT, DP, KS, UM, KM, JP, and HS revised the draft. All authors contributed critically to the drafts and gave final approval for publication.

## Competing interests

None declared.

## Acknowledgements

This study was supported by the Academy of Finland projects Nitrobiome (grant no 342362, 346516, 361980) and the ACCC Flagship funded by the Academy of Finland (grant no 337550, 357905, 359343). KS received funding from the Horizon Europe project ALFAwetlands (grant no 478 101056844). UM received funding from the Estonian Research Council (PRG2032 and Center of Excellence AgroCropFuture TK200), the European Union Horizon program (grant no 101079192), and the European Research Council (ERC) (grant no 101096403). KM received funding from project AdAgriF - Advanced methods of greenhouse gases emission reduction and sequestration in agriculture and forest landscape for climate change mitigation (CZ.02.01.01/00/22_008/0004635); the Ministry of Education, Youth and Sports of CR within the CzeCOS program (grant no LM2023048); and the Ministry of Education, Youth and Sports of CR within the LU - INTER-EXCELLENCE II (2022–2029) program (grant no LUC23162). We thank Kenttärova ICOS station and Finnish Meteorological Institute for access to the spruce forest; Kuopio City for access to the Puijo SMEAR station spruce forest; Mikael Aminoff for permitting us to sample the boreal Beech forest in Rilax manor, Bromarv, Raasepori.

## Notes

### Competing Interest Statement

The authors have declared no competing interest.

