## Supplementary Table and figures for "Tree species and tissue-specific variation in methane dynamics and methane-cycling genetic potential across European forest trees"

**Table S1.** Pairwise species comparisons of CH_4_‑cycling gene abundance and CH_4_ exchanges in shoots.

*Indicates a significant difference (*p* < 0.05).

|  | comparison | Effect size | 95% CI | *P* value | FDR–adjusted *P* value |
| --- | --- | --- | --- | --- | --- |
| CH_4_ exchange | Beech / Birch | -0.042554602 | -0.129–0.044 | 0.295 | 0.884 |
|  | Beech / Hornbeam | 0.014728216 | -0.089–0.119 | 0.899 | 0.963 |
|  | Beech / Spruce | -0.008798051 | -0.1–0.083 | 0.963 | 0.963 |
|  | Birch / Hornbeam | 0.057282818 | -0.048–0.163 | 0.232 | 0.884 |
|  | Birch / Spruce | 0.033756551 | -0.036–0.104 | 0.460 | 0.920 |
|  | Hornbeam / Spruce | -0.02352626 | -0.133–0.086 | 0.74 | 0.963 |
| *mcrA* | Beech / Birch | 0,00315568 | 0–0.02 | <0.0001 | <0.0001* |
|  | Beech / Hornbeam | 1 | 0.115–8.726 | 1 | 1 |
|  | Beech / Spruce | 0.01695989 | 0.003–0.099 | <0.0001 | <0.0001* |
|  | Birch / Hornbeam | 316.888754 | 33.825–2968.725 | <0.0001 | <0.0001* |
|  | Birch / Spruce | 5.3743983 | 0.841–34.355 | 0.076 | 0.091 |
|  | Hornbeam / Spruce | 0.01695989 | 0.002–0.148 | 0.0002 | 0.0003* |
| *mmoX* | Beech / Birch | 0.00932455 | 0–0.854 | 0.043 | 0.128 |
|  | Beech / Hornbeam | 0.02745578 | 0–9.027 | 0.224 | 0.336 |
|  | Beech / Spruce | 3.00504144 | 0.031–293.562 | 0.638 | 0.706 |
|  | Birch / Hornbeam | 2.94446209 | 0.011–803.558 | 0.706 | 0.706 |
|  | Birch / Spruce | 322.272065 | 17.85–5818.34 | <0.0001 | 0.0005* |
|  | Hornbeam / Spruce | 109.450234 | 0.375–31967.826 | 0.105 | 0.210 |
| *pmoA* | Beech / Birch | 0.00138307 | 0–0.009 | <0.0001 | <0.0001* |
|  | Beech / Hornbeam | 1 | 0.112–8.924 | 1 | 1 |
|  | Beech / Spruce | 0.00099915 | 0–0.006 | <0.0001 | <0.0001* |
|  | Birch / Hornbeam | 723.031435 | 75.406–6932.775 | <0.0001 | <0.0001* |
|  | Birch / Spruce | 0.72241329 | 0.111–4.708 | 0.734 | 0.881 |
|  | Hornbeam / Spruce | 0.00099915 | 0–0.009 | <0.0001 | <0.0001* |

**Table S2.** Pairwise species comparisons of stem wood CH_4_ concentration and CH_4_‑cycling gene abundance in wood cores.

|  | comparison | Effect size | 95% CI | *P* value | FDR–adjusted *P* value |
| --- | --- | --- | --- | --- | --- |
| CH_4_ concentration | Beech / Birch | 0.5462466 | 0.455–0.656 | <0.0001 | <0.0001* |
|  | Beech / Hornbeam | 2.4241267 | 1.887–3.114 | <0.0001 | <0.0001* |
|  | Beech / Spruce | 1.8191216 | 1.507–2.195 | <0.0001 | <0.0001* |
|  | Birch / Hornbeam | 1.3241710 | 1.039–1.687 | 0.023 | 0.027* |
|  | Birch / Spruce | 0.9936891 | 0.833–1.185 | 0.944 | 0.944 |
|  | Hornbeam / Spruce | 0.7504235 | 0.587–0.96 | 0.022 | 0.028* |
| *mcrA* | Birch / Beech | 0.03928507 | 0.001–2.597 | 0.130 | 0.195 |
|  | Birch / Hornbeam | 0.53316697 | 0.002–122.948 | 0.821 | 0.821 |
|  | Birch / Spruce | 162.976037 | 22.465–1182.344 | <0.0001 | <0.0001* |
|  | Beech / Hornbeam | 13.5717438 | 0.039–4748.195 | 0.383 | 0.459 |
|  | Beech / Spruce | 4148.54847 | 58.813–292630.646 | 0.0001 | 0.0004* |
|  | Hornbeam / Spruce | 305.675419 | 1.257–74316.837 | 0.041 | 0.082 |
| *mmoX* | Birch / Beech | 0.10409394 | 0.023–0.476 | 0.004 | 0.005* |
|  | Birch / Hornbeam | 0.21299243 | 0.022–2.029 | 0.179 | 0.214 |
|  | Birch / Spruce | 15.0271533 | 2.906–77.702 | 0.001 | 0.002* |
|  | Beech / Hornbeam | 2.04615591 | 0.226–18.511 | 0.524 | 0.524 |
|  | Beech / Spruce | 144.361463 | 29.999–694.705 | <0.0001 | <0.0001* |
|  | Hornbeam / Spruce | 70.5525234 | 7.151–696.121 | 0.0003 | 0.0008* |
| *pmoA* | Birch / Beech | 0.09955034 | 0.021–0.465 | 0.0033 | 0.0040* |
|  | Birch / Hornbeam | 44.803519 | 4.555–440.666 | 0.0011 | 0.0017* |
|  | Birch / Spruce | 366.831045 | 69.318–1941.269 | <0.0001 | <0.0001* |
|  | beech / Hornbeam | 450.058903 | 48.228–4199.922 | <0.0001 | <0.0001* |
|  | beech / Spruce | 3684.8797 | 748.95–18129.831 | <0.0001 | <0.0001* |
|  | Hornbeam / Spruce | 8.18754984 | 0.803–83.434 | 0.076 | 0.076 |

*Indicates a significant difference (*p* < 0.05).

**Table S3.** Mixed models (Gamma, log link) evaluating tree species effects on CH_4_-cycling genes and CH_4_ dynamics.

| Type of tissues | variables | Marginal R^2^ | Conditional R^2^ | Effect variance |
| --- | --- | --- | --- | --- |
| shoot | *mcrA* | 0.840 | NA | - |
|  | *mmoX* | 0.431 | 0.940 | 0.509 |
|  | *pmoA* | 0.905 | NA | - |
|  | CH_4_ exchange | 0.301 | NA | - |
| Wood core | *mcrA* | 0.536 | 0.955 | 0.419 |
|  | *mmoX* | 0.774 | NA | - |
|  | *pmoA* | 0.909 | NA | - |
|  | CH_4_ concentration | 0.729 | NA | - |

Marginal R² represents variance explained by species; conditional R² includes location random effects.

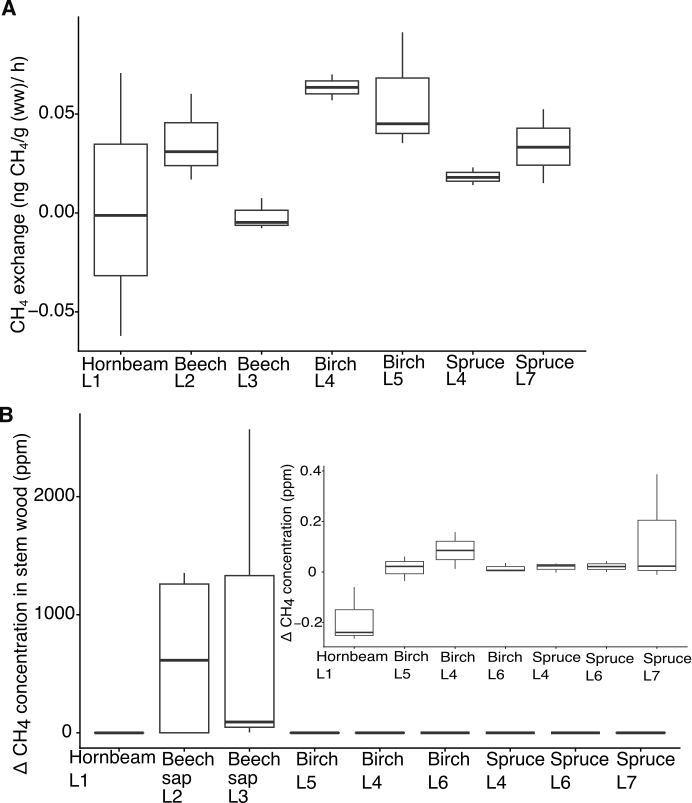

**Figure S1.** CH_4_ exchange in shoots (A) and ∆ CH_4_ concentration (i.e. CH_4_ concentration in the stem wood – ambient CH_4_ concentration) in stem wood (B) across locations. Beech sap means beech sapwood, and Beech heart means beech heartwood. L1= Lanžhot, Czech Republic; L2= Štítná nad Vláří, Czech Republic; L3=Bromarv, Finland; L4=Agali, Estonia; L5= Kiidjärve, Estonia; L6=Puijo, Finland; L7=Kenttärova-Pallas, Finland.

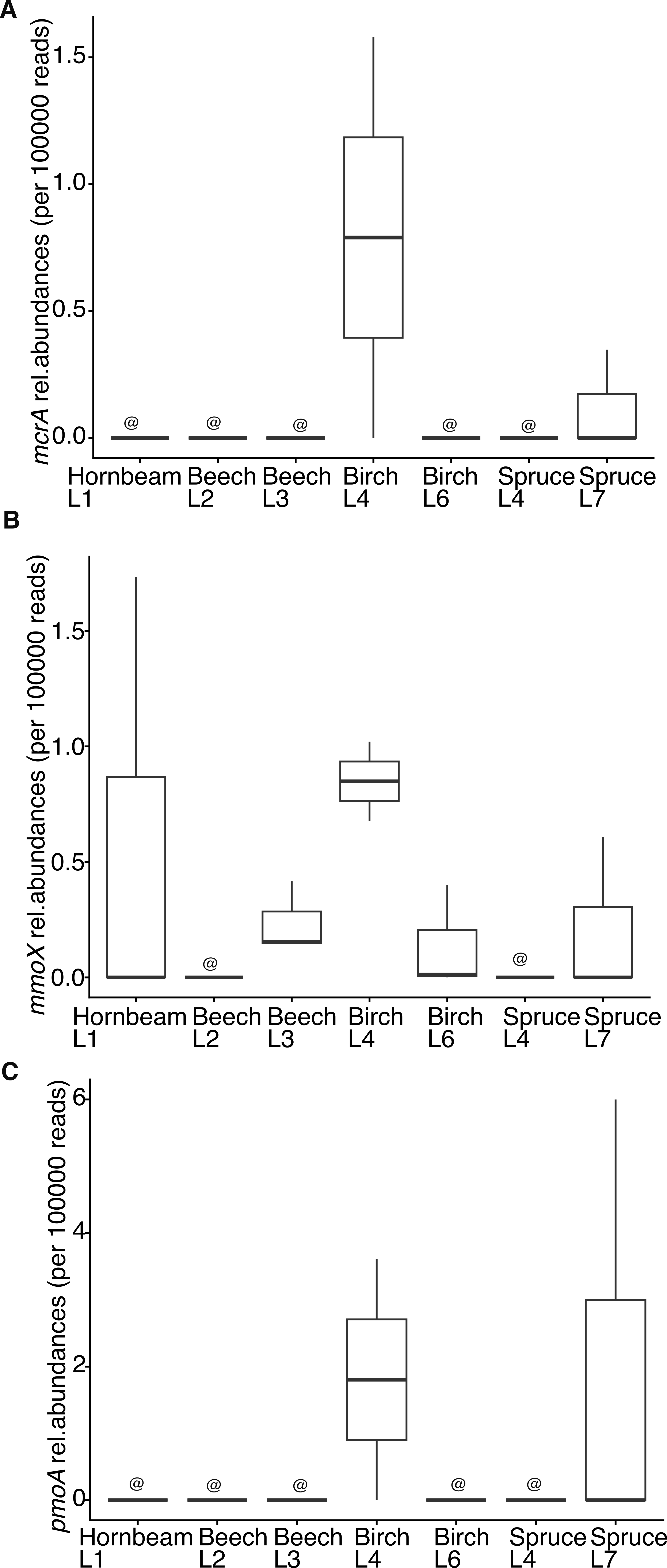

**Figure S2.** CH_4_ cycling gene in shoots (A-C) across locations. @ indicates that no reads were detected, and relative abundance is below the detection limit. L1= Lanžhot, Czech Republic; L2= Štítná nad Vláří, Czech Republic; L3=Bromarv, Finland; L4=Agali, Estonia; L6=Puijo, Finland; L7=Kenttärova-Pallas, Finland.

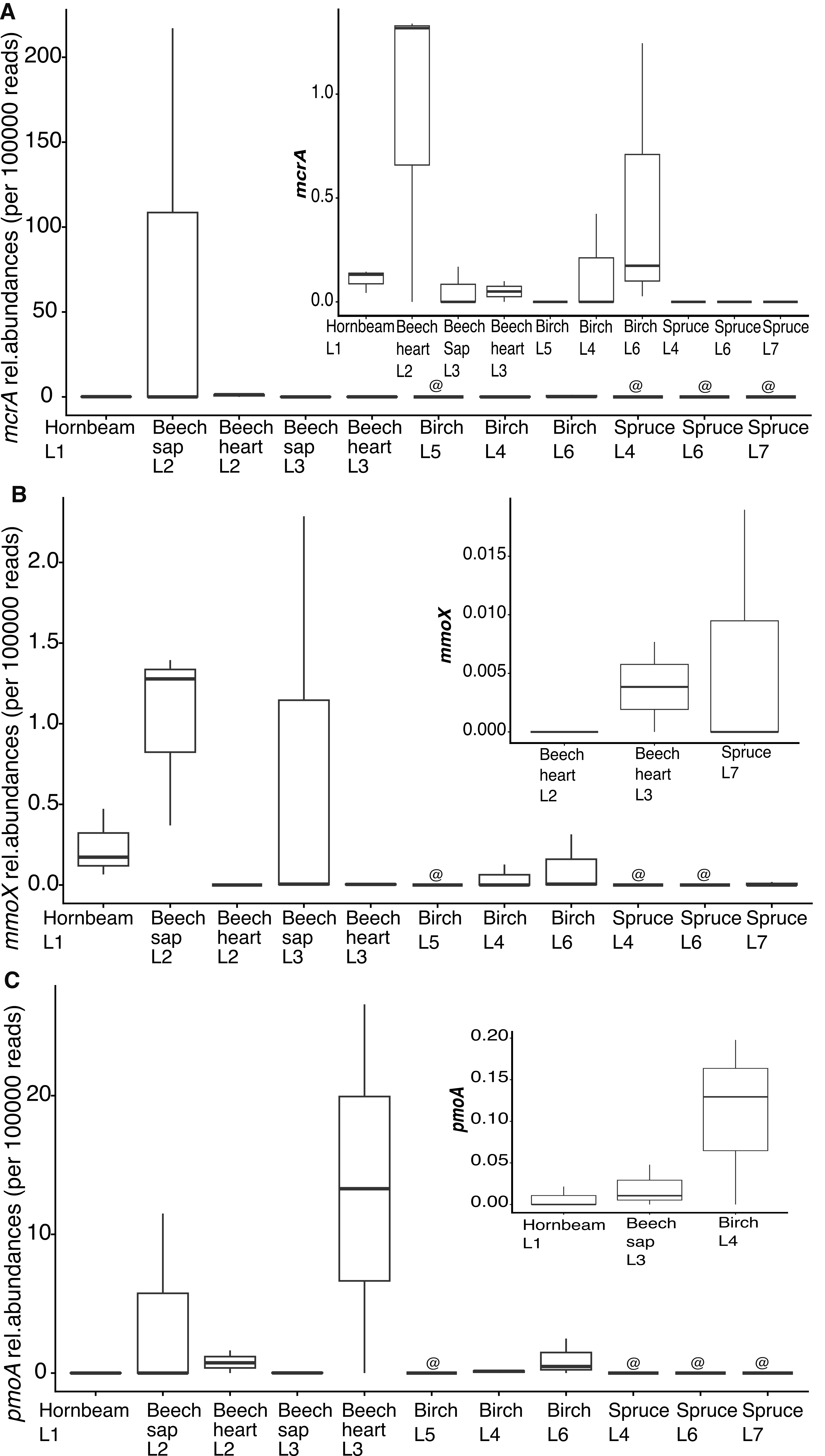

**Figure S3.** CH_4_ cycling gene in wood cores (A-C) across locations. Beech sap means beech sapwood, and Beech heart means beech heartwood. @ indicates that no reads were detected, and relative abundance is below the detection limit. L1= Lanžhot, Czech Republic; L2= Štítná nad Vláří, Czech Republic; L3=Bromarv, Finland; L4=Agali, Estonia; L5= Kiidjärve, Estonia; L6=Puijo, Finland; L7=Kenttärova-Pallas, Finland.

**Table S4.** Relative abundance (%) of *mmoX*-associated microbial taxa in shoot samples based on species-level taxonomic classification across sampling locations.

| **Species** | **Hornbeam L1** | **Beech L2** | **Beech L3** | **Birch L4** | **Birch L6** | **Spruce L4** | **Spruce L7** |
| --- | --- | --- | --- | --- | --- | --- | --- |
| *Acidiphilium cryptum* | 0.00 | 0.00 | 0.00 | 0.00 | 4.88 | 0.00 | 4.26 |
| *Amycolatopsis acidiphila* | 3.14 | 0.00 | 1.61 | 0.00 | 0.00 | 0.00 | 0.00 |
| *Amycolatopsis mediterranei* | 0.63 | 0.00 | 0.00 | 20.00 | 0.00 | 0.00 | 0.00 |
| *Amycolatopsis methanolica* | 28.30 | 0.00 | 22.58 | 0.00 | 0.00 | 0.00 | 0.00 |
| *Amycolatopsis sp.* | 0.63 | 0.00 | 0.00 | 0.00 | 0.00 | 0.00 | 0.00 |
| *Azoarcus olearius* | 0,63 | 0.00 | 0.00 | 0.00 | 17.07 | 0.00 | 14.89 |
| *Baekduia alba* | 11.32 | 0.00 | 16.13 | 0.00 | 0.00 | 0.00 | 0.00 |
| *Bradyrhizobium erythrophlei* | 0.00 | 0.00 | 1.61 | 0.00 | 2.44 | 0.00 | 2.13 |
| *Bradyrhizobium oligotrophicum* | 0.63 | 0.00 | 9.68 | 20.00 | 26.83 | 0.00 | 21.28 |
| *Bradyrhizobium quebecense* | 0.00 | 0.00 | 0.00 | 0.00 | 2.44 | 0.00 | 2.13 |
| *Caballeronia zhejiangensis* | 0.00 | 0.00 | 0.00 | 40.00 | 2.44 | 0.00 | 0.00 |
| *Frankia casuarinae* | 2.52 | 0.00 | 1.61 | 0.00 | 0.00 | 0.00 | 0.00 |
| *Gordonia amarae* | 6.29 | 0.00 | 3.23 | 0.00 | 0.00 | 0.00 | 0.00 |
| *Gordonia bronchialis* | 5.03 | 0.00 | 0.00 | 0.00 | 0.00 | 0.00 | 0.00 |
| *Gordonia polyisoprenivorans* | 0.63 | 0.00 | 0.00 | 0.00 | 0.00 | 0.00 | 0.00 |
| *Hartmannibacter diazotrophicus* | 0.00 | 0.00 | 0.00 | 0.00 | 2.44 | 0.00 | 2.13 |
| *Kribbella qitaiheensis* | 11.95 | 0.00 | 1.61 | 0.00 | 0.00 | 0.00 | 0.00 |
| *Kutzneria chonburiensis* | 0.63 | 0.00 | 4.84 | 0.00 | 0.00 | 0.00 | 0.00 |
| *Methylobacterium brachiatum* | 0.00 | 0.00 | 0.00 | 0.00 | 7.32 | 0.00 | 8.51 |
| *Mycolicibacterium goodii* | 0.63 | 0.00 | 0.00 | 0.00 | 0.00 | 0.00 | 0.00 |
| *Mycolicibacterium tokaiense* | 1.26 | 0.00 | 0.00 | 0.00 | 0.00 | 0.00 | 0.00 |
| *Nakamurella panacisegetis* | 5.03 | 0.00 | 0.00 | 0.00 | 0.00 | 0.00 | 0.00 |
| *Nocardia farcinica* | 0.63 | 0.00 | 3.23 | 0.00 | 0.00 | 0.00 | 0.00 |
| *Nocardioides dokdonensis* | 0.63 | 0.00 | 4.84 | 0.00 | 0.00 | 0.00 | 0.00 |
| *Nocardioides panacis* | 0.63 | 0.00 | 0.00 | 20.00 | 0.00 | 0.00 | 12.77 |
| *Pseudonocardia autotrophica* | 0.00 | 0.00 | 1.61 | 0.00 | 0.00 | 0.00 | 0.00 |
| *Pseudonocardia broussonetiae* | 1.26 | 0.00 | 0.00 | 0.00 | 0.00 | 0.00 | 0.00 |
| *Pseudonocardia dioxanivorans* | 10.69 | 0.00 | 14.52 | 0.00 | 0.00 | 0.00 | 2.13 |
| *Pseudonocardia petroleophila* | 2.52 | 0.00 | 0.00 | 0.00 | 0.00 | 0.00 | 0.00 |
| *Rhodococcoides fascians* | 3.77 | 0.00 | 11.29 | 0.00 | 0.00 | 0.00 | 0.00 |
| *Skermanella pratensis* | 0.63 | 0.00 | 1.61 | 0.00 | 34.15 | 0.00 | 29.79 |

L1= Lanžhot, Czech Republic; L2= Štítná nad Vláří, Czech Republic; L3=Bromarv, Finland; L4=Agali, Estonia; L6=Puijo, Finland; L7=Kenttärova-Pallas, Finland.

**Table S5.** Relative abundance (%) of *mmoX*-associated microbial taxa in wood cores samples based on species-level taxonomic classification across sampling locations.

| **Species** | **Hornbeam L1** | **Beech sap L2** | **Beech heart L2** | **Beech sap L3** | **Beech heart L3** | **Birch L5** | **Birch L4** | **Birch L6** | **Spruce L4** | **Spruce L6** | **Spruce L7** |
| --- | --- | --- | --- | --- | --- | --- | --- | --- | --- | --- | --- |
| *Acidiphilium cryptum* | 1.72 | 0.00 | 0.00 | 2.59 | 0.00 | 0.00 | 0.00 | 0.00 | 0.00 | 0.00 | 0.00 |
| *Amycolatopsis acidiphila* | 3.45 | 0.33 | 0.00 | 0.00 | 0.00 | 0.00 | 0.00 | 0.00 | 0.00 | 0.00 | 0.00 |
| *Amycolatopsis mediterranei* | 1.72 | 3.62 | 0.00 | 0.52 | 0.00 | 0.00 | 0.00 | 0.00 | 0.00 | 0.00 | 0.00 |
| *Amycolatopsis methanolica* | 37.93 | 13.82 | 0.00 | 10.36 | 0.00 | 0.00 | 0.00 | 22.45 | 0.00 | 0.00 | 0.00 |
| *Amycolatopsis sp.* | 0.00 | 0.33 | 0.00 | 0.00 | 0.00 | 0.00 | 0.00 | 0.00 | 0.00 | 0.00 | 0.00 |
| *Azoarcus olearius* | 0.00 | 2.30 | 0.00 | 5.18 | 0.00 | 0.00 | 0.00 | 2.04 | 0.00 | 0.00 | 0.00 |
| *Baekduia alba* | 3.45 | 16.12 | 0.00 | 26.42 | 0.00 | 0.00 | 11.11 | 4.08 | 0.00 | 0.00 | 100.00 |
| *Bradyrhizobium erythrophlei* | 0.00 | 2.30 | 0.00 | 1.04 | 0.00 | 0.00 | 0.00 | 2.04 | 0.00 | 0.00 | 0.00 |
| *Bradyrhizobium icense* | 1.72 | 0.00 | 0.00 | 0.00 | 0.00 | 0.00 | 0.00 | 0.00 | 0.00 | 0.00 | 0.00 |
| *Bradyrhizobium oligotrophicum* | 1.72 | 9.21 | 0.00 | 23.32 | 0.00 | 0.00 | 44.44 | 0.00 | 0.00 | 0.00 | 0.00 |
| *Bradyrhizobium pachyrhizi* | 0.00 | 0.33 | 0.00 | 0.00 | 0.00 | 0.00 | 0.00 | 0.00 | 0.00 | 0.00 | 0.00 |
| *Bradyrhizobium quebecense* | 0.00 | 0.66 | 0.00 | 0.00 | 0.00 | 0.00 | 0.00 | 0.00 | 0.00 | 0.00 | 0.00 |
| *Bradyrhizobium septentrionale* | 0.00 | 0.00 | 0.00 | 0.52 | 0.00 | 0.00 | 0.00 | 12.24 | 0.00 | 0.00 | 0.00 |
| *Frankia casuarinae* | 6.90 | 9.21 | 0.00 | 2.07 | 0.00 | 0.00 | 0.00 | 0.00 | 0.00 | 0.00 | 0.00 |
| *Gordonia amarae* | 1.72 | 0.00 | 0.00 | 0.00 | 0.00 | 0.00 | 0.00 | 14.29 | 0.00 | 0.00 | 0.00 |
| *Gordonia bronchialis* | 0.00 | 0.00 | 0.00 | 0.52 | 0.00 | 0.00 | 22.22 | 0.00 | 0.00 | 0.00 | 0.00 |
| *Gordonia polyisoprenivorans* | 1.72 | 0.00 | 0.00 | 0.00 | 0.00 | 0.00 | 0.00 | 0.00 | 0.00 | 0.00 | 0.00 |
| *Kribbella qitaiheensis* | 5.17 | 2.30 | 0.00 | 1.55 | 0.00 | 0.00 | 0.00 | 0.00 | 0.00 | 0.00 | 0.00 |
| *Kutzneria chonburiensis* | 3.45 | 5.59 | 0.00 | 5.70 | 0.00 | 0.00 | 0,00 | 6.12 | 0.00 | 0.00 | 0.00 |
| *Marinibacterium anthonyi* | 3.45 | 0.33 | 0.00 | 0.52 | 0.00 | 0.00 | 0.00 | 0.00 | 0.00 | 0.00 | 0.00 |
| *Mesorhizobium loti* | 0.00 | 0.00 | 0.00 | 0.52 | 0.00 | 0.00 | 11.11 | 0.00 | 0.00 | 0.00 | 0.00 |
| *Methylobacterium brachiatum* | 6.90 | 0.33 | 0.00 | 1.04 | 0.00 | 0.00 | 0.00 | 2.04 | 0.00 | 0.00 | 0.00 |
| *Mycolicibacter terrae* | 0.00 | 0.66 | 0.00 | 0.52 | 0.00 | 0.00 | 0.00 | 0.00 | 0.00 | 0.00 | 0.00 |
| *Mycolicibacterium goodii* | 1.72 | 0.00 | 0.00 | 0.00 | 0.00 | 0.00 | 0.00 | 0.00 | 0.00 | 0.00 | 0.00 |
| *Mycolicibacterium hodleri* | 0.00 | 0.00 | 0.00 | 0.00 | 100.00 | 0.00 | 0.00 | 10.20 | 0.00 | 0.00 | 0.00 |
| *Nakamurella panacisegetis* | 0.00 | 6.58 | 0.00 | 0.00 | 0.00 | 0.00 | 0,00 | 6.12 | 0.00 | 0.00 | 0.00 |
| *Nocardia farcinica* | 0.00 | 0.66 | 0.00 | 0.00 | 0.00 | 0.00 | 0.00 | 0.00 | 0.00 | 0.00 | 0.00 |
| *Nocardioides dokdonensis* | 0.00 | 0.33 | 0.00 | 0.00 | 0.00 | 0.00 | 0.00 | 0.00 | 0.00 | 0.00 | 0.00 |
| *Nocardioides panacis* | 3.45 | 2.63 | 0.00 | 0.52 | 0.00 | 0.00 | 0.00 | 8.16 | 0.00 | 0.00 | 0.00 |
| *Pseudonocardia autotrophica* | 0.00 | 0.33 | 0.00 | 0.00 | 0.00 | 0.00 | 0.00 | 0.00 | 0.00 | 0.00 | 0.00 |
| *Pseudonocardia broussonetiae* | 0.00 | 0,66 | 0.00 | 0.00 | 0.00 | 0.00 | 0.00 | 0.00 | 0.00 | 0.00 | 0.00 |
| *Pseudonocardia dioxanivorans* | 6.90 | 11.51 | 0.00 | 8.81 | 0.00 | 0.00 | 11.11 | 4.08 | 0.00 | 0.00 | 0.00 |
| *Rhizobium* | 0.00 | 0.33 | 0.00 | 0.00 | 0.00 | 0.00 | 0.00 | 0.00 | 0.00 | 0.00 | 0.00 |
| *Rhodococcoides fascians* | 3.45 | 0.00 | 0.00 | 0.00 | 0.00 | 0.00 | 0.00 | 0.00 | 0.00 | 0.00 | 0.00 |
| *Rhodococcus opacus* | 0.00 | 0.00 | 0.00 | 0.00 | 0.00 | 0.00 | 0.00 | 4.08 | 0.00 | 0.00 | 0.00 |
| *Skermanella pratensis* | 3.45 | 9.54 | 0.00 | 8.29 | 0.00 | 0.00 | 0.00 | 2.04 | 0.00 | 0.00 | 0.00 |

L1= Lanžhot, Czech Republic; L2= Štítná nad Vláří, Czech Republic; L3=Bromarv, Finland; L4=Agali, Estonia; L5= Kiidjärve, Estonia; L6=Puijo, Finland; L7=Kenttärova-Pallas, Finland.

**Table S6.** Relative abundance (%) of *pmoA*-associated microbial taxa in shoot samples based on species-level taxonomic classification across sampling locations.

| **Species** | **Hornbeam L1** | **Beech L2** | **Beech L3** | **Birch L4** | **Birch L6** | **Spruce L4** | **Spruce L7** |
| --- | --- | --- | --- | --- | --- | --- | --- |
| *Beijerinckiaceae bacterium* | 0.00 | 0.00 | 0.00 | 12.50 | 0.00 | 0.00 | 0.00 |
| *Methylocystis echinoides* | 0.00 | 0.00 | 0.00 | 12.50 | 0.00 | 0.00 | 0.00 |
| *Methylocystis heyeri* | 0.00 | 0.00 | 0.00 | 75.00 | 0.00 | 0.00 | 0.00 |
| *Methylomicrobium album* | 0.00 | 0.00 | 0.00 | 0.00 | 0.00 | 0.00 | 37.68 |
| *Nitrosococcus oceani* | 0.00 | 0.00 | 0.00 | 0.00 | 0.00 | 0.00 | 20.29 |
| *Nitrosomonas cryotolerans* | 0.00 | 0.00 | 0.00 | 0.00 | 0.00 | 0.00 | 18.84 |
| *Nitrosospira multiformis* | 0.00 | 0.00 | 0.00 | 0.00 | 0.00 | 0.00 | 21.74 |
| *Nitrosovibrio tenuis* | 0.00 | 0.00 | 0.00 | 0.00 | 0.00 | 0.00 | 1.45 |

L1= Lanžhot, Czech Republic; L2= Štítná nad Vláří, Czech Republic; L3=Bromarv, Finland; L4=Agali, Estonia; L6=Puijo, Finland; L7=Kenttärova-Pallas, Finland.

**Table S7.** Relative abundance (%) of *pmoA*-associated microbial taxa in wood core samples based on species-level taxonomic classification across sampling locations.

| **Species** | **Hornbeam L1** | **Beech sap L2** | **Beech heart L2** | **Beech sap L3** | **Beech sap L3** | **Birch L5** | **Birch L4** | **birch L6** | **Spruce L4** | **Spruce L6** | **Spruce L7** |
| --- | --- | --- | --- | --- | --- | --- | --- | --- | --- | --- | --- |
| *Beijerinckiaceae bacterium* | 0.00 | 6.09 | 0.00 | 0.00 | 0.00 | 0.00 | 5.00 | 0.00 | 0.00 | 0.00 | 0.00 |
| *Caldinitratiruptor microaerophilus* | 0.00 | 0.00 | 0.00 | 0.00 | 0.00 | 0.00 | 0.00 | 1.41 | 0.00 | 0.00 | 0.00 |
| *Candidatus Binatia* | 0.00 | 0.87 | 0.00 | 0.00 | 0.00 | 0.00 | 0.00 | 0.00 | 0.00 | 0.00 | 0.00 |
| *Candidatus Methylomirabilis oxygeniifera* | 0.00 | 6.09 | 0.00 | 1.44 | 0.00 | 0.00 | 25.00 | 54.93 | 0.00 | 0.00 | 0.00 |
| *Candidatus Methylumidiphilus alinenensis* | 100.00 | 0.00 | 0.00 | 6.47 | 0.00 | 0.00 | 0.00 | 0.00 | 0.00 | 0.00 | 0.00 |
| *Candidatus Nitrosoglobus terrae* | 0.00 | 0.00 | 0.00 | 0.00 | 0.00 | 0.00 | 0.00 | 2.82 | 0.00 | 0.00 | 0.00 |
| *Methylobacter luteus* | 0.00 | 0.00 | 0.00 | 5.04 | 0.00 | 0.00 | 0.00 | 0.00 | 0.00 | 0.00 | 0.00 |
| *Methylobacter tundripaludum SV96* | 0.00 | 0.00 | 16.00 | 0.00 | 0.00 | 0.00 | 0.00 | 0.00 | 0.00 | 0.00 | 0.00 |
| *Methylocaldum gracile* | 0.00 | 0.00 | 8.00 | 0.00 | 0.00 | 0.00 | 0.00 | 0.00 | 0.00 | 0.00 | 0.00 |
| *Methylocapsa acidiphila* | 0.00 | 0.00 | 0.00 | 1.44 | 0.00 | 0.00 | 0.00 | 39.44 | 0.00 | 0.00 | 0.00 |
| *Methylocystis echinoides* | 0.00 | 0.00 | 8.00 | 2.88 | 0.00 | 0.00 | 0.00 | 0.00 | 0.00 | 0.00 | 0.00 |
| *Methylocystis heyeri* | 0.00 | 0.87 | 20.00 | 55.40 | 0.00 | 0.00 | 0.00 | 1.41 | 0.00 | 0.00 | 0.00 |
| *Methylocystis hirsuta* | 0.00 | 0.00 | 16.00 | 19.42 | 0.00 | 0.00 | 0.00 | 0.00 | 0.00 | 0.00 | 0.00 |
| *Methylomicrobium album* | 0.00 | 24.35 | 0.00 | 0.00 | 0.00 | 0.00 | 5.00 | 0.00 | 0.00 | 0.00 | 0.00 |
| *Methylosinus acidophilus* | 0.00 | 0.00 | 0.00 | 1.44 | 0.00 | 0.00 | 0.00 | 0.00 | 0.00 | 0.00 | 0.00 |
| *Methylosoma difficile* | 0.00 | 0.00 | 0.00 | 5.04 | 0.00 | 0.00 | 0.00 | 0.00 | 0.00 | 0.00 | 0.00 |
| *Nitrosococcus oceani* | 0.00 | 13.04 | 0.00 | 1.44 | 0.00 | 0.00 | 0.00 | 0.00 | 0.00 | 0.00 | 0.00 |
| *Nitrosomonas cryotolerans* | 0.00 | 3.48 | 0.00 | 0.00 | 0.00 | 0.00 | 0.00 | 0.00 | 0.00 | 0.00 | 0.00 |
| *Nitrosomonas oligotropha* | 0.00 | 0.87 | 0.00 | 0.00 | 0.00 | 0.00 | 0.00 | 0.00 | 0.00 | 0.00 | 0.00 |
| *Nitrosospira multiformis* | 0.00 | 37.39 | 16.00 | 0.00 | 0.00 | 0.00 | 0.00 | 0.00 | 0.00 | 0.00 | 0.00 |
| *Nitrosovibrio tenuis* | 0.00 | 6.09 | 16.00 | 0.00 | 0.00 | 0.00 | 65.00 | 0.00 | 0.00 | 0.00 | 0.00 |

L1= Lanžhot, Czech Republic; L2= Štítná nad Vláří, Czech Republic; L3=Bromarv, Finland; L4=Agali, Estonia; L5= Kiidjärve, Estonia; L6=Puijo, Finland; L7=Kenttärova-Pallas, Finland.

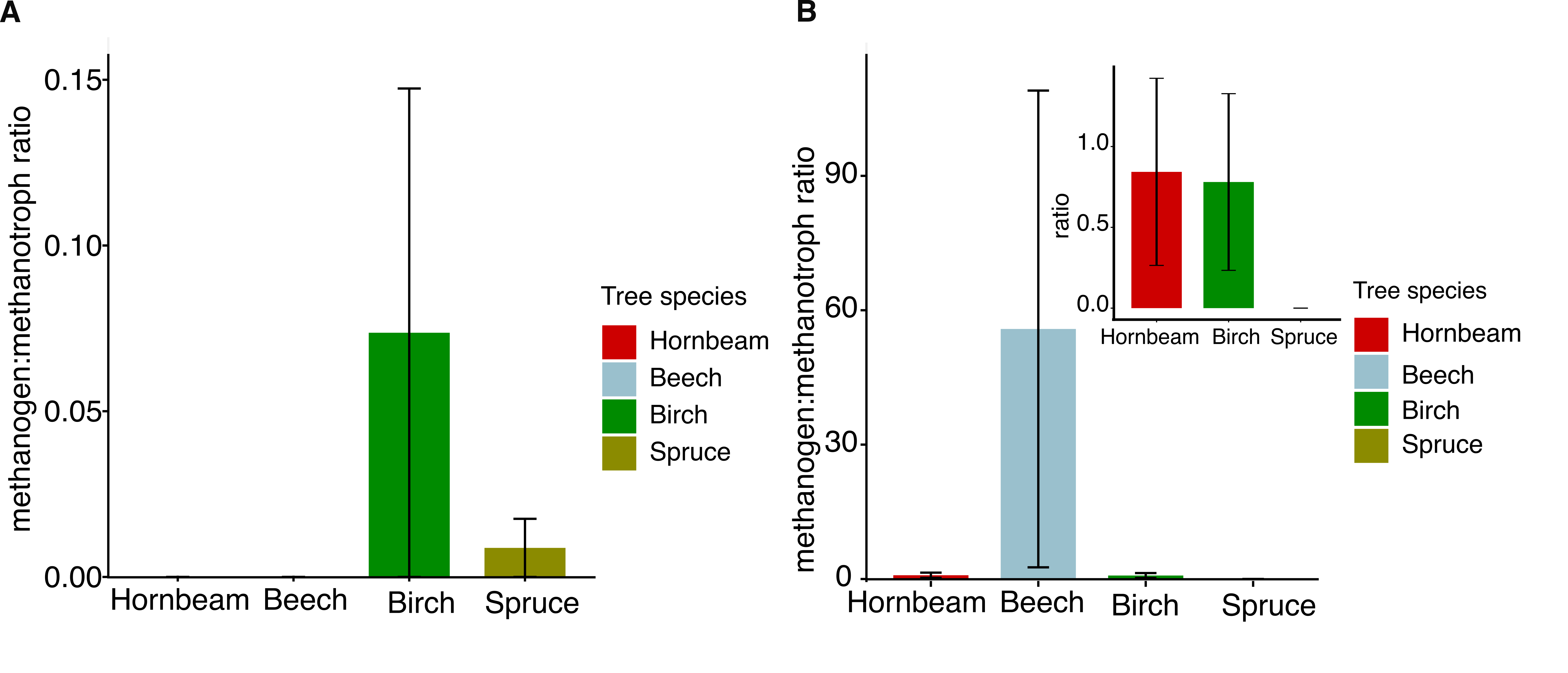

**Figure S4.** Methanogen: methanotroph ratio in shoots (A) and wood cores (B) across tree species.
